# « I see a voice »: Ear muscle contraction reflects successive phases of brainstem gaze control signals in humans

**DOI:** 10.64898/2026.12.22.776072

**Authors:** Tymothée Poitou, Pierre M. Daye, Pierre Pouget

**Affiliations:** Institut du Cerveau (ICM), Sorbonne University, INSERM UMRS 975, CNRS 7225 Paris, France; neuroClues^™^, P3Lab, Louvain-la-Neuve, Belgium; Faculté de médecine et pharmacie, UMons, Mons, Belgium

## Abstract

Humans do not ostensibly orient their ears to improve their sensory inputs anymore, yet a vestigial ear muscle still contracts with lateral gaze. Here through synchronous recordings of eye tracking and electromyographic activity of both transverse auricular muscles (TAM), we show that a TAM pre-saccadic depression starts towards the end of a central gaze fixation, followed by a saccade-locked contraction dominated by the movement contralateral muscle and a sustained post-saccadic activity. These activities are consistent with the fixation, saccade and integration stages of brainstem gaze control.

## Main text

“I see a voice: now will I to the chink, To spy an I can hear my Thisby’s face.”^1^ When William Shakespeare, through the voice of Bottom, gives expression to this sensation—albeit for primarily comic effect—he may well have already intuited an ecological perspective on the interactions between visual and auditory perceptions and the ocular motor activity. From a physiological point of view, it is known that many mammals orient their pinnae toward salient events, aligning acoustic gain with the direction of gaze^2^.

Over the course of evolution, humans lost this ability, but the auricular muscles persist. More than a century ago, Wilson described a small movement of the ears accompanying lateral gaze and named it the oculo-auricular phenomenon (OAP)^3^. Clinical reports confirmed the association, and electromyographic (EMG) studies located it to the retro-auricular and transverse auricular muscles (TAM)^4–7^. Auricular muscle contraction also follows the direction of auditory attention, suggesting a vestigial pinna-orienting system in humans^8,9^.

Where in the gaze-control circuit the oculo-auricular phenomenon originates remains unknown but hypotheses about the role of the superior colliculus (SC) have been proposed^4,7^. In the cat, the SC controls the pinnae through two routes: a pinna-related paralemniscal zone (PLZ) of the lateral midbrain tegmentum, which receives projections from the deep collicular layers and projects to the motoneurons of the pinna muscles, and mono- and disynaptic pathways from both colliculi to facial motoneurons, including those of the pinna^10–12^. The saccadic circuit has three stages with distinct temporal signatures. Fixation is held by tonic activity of rostral SC neurons projecting to the brainstem omnipause neurons (OPN) of the pontine reticular formation, in the nucleus raphe interpositus^13,14^. The saccade initial acceleration is driven by a phasic burst in the caudal SC projecting to the burst neurons of the paramedian pontine reticular formation (PPRF)^15^. Finally, gaze holding results from the continuous integration of this saccadic burst into a sustained eye-position signal by the nucleus prepositus hypoglossi (NPH)^13–17^. Therefore, as SC projects to PPRF then PLZ, the TAM contraction should reflect the reported SC activity related to each saccadic stage.

We recorded surface EMG from the left and right TAMs simultaneously with eye tracking in 16 healthy adults, 13 of whom were analysed (details provided in the Online Methods). Participants performed maximal horizontal pro-saccades, and one participant also performed anti-saccades (Fig. 1a,b). Gap (central fixation disappears before target presentation) and overlap (central fixation remains visible during target presentation) conditions were tested during pro-saccades (Fig. 2a,b). Additional blocks tested several amplitudes (10°, 20°, maximal) and direction (maximal vertical saccades; Supplementary Fig. 1). In the classical anti-saccade condition, subjects were requested to move their eyes in the opposite direction from the target to dissociate the sensory input from the saccadic motor action^18^.

**Fig. 1.**
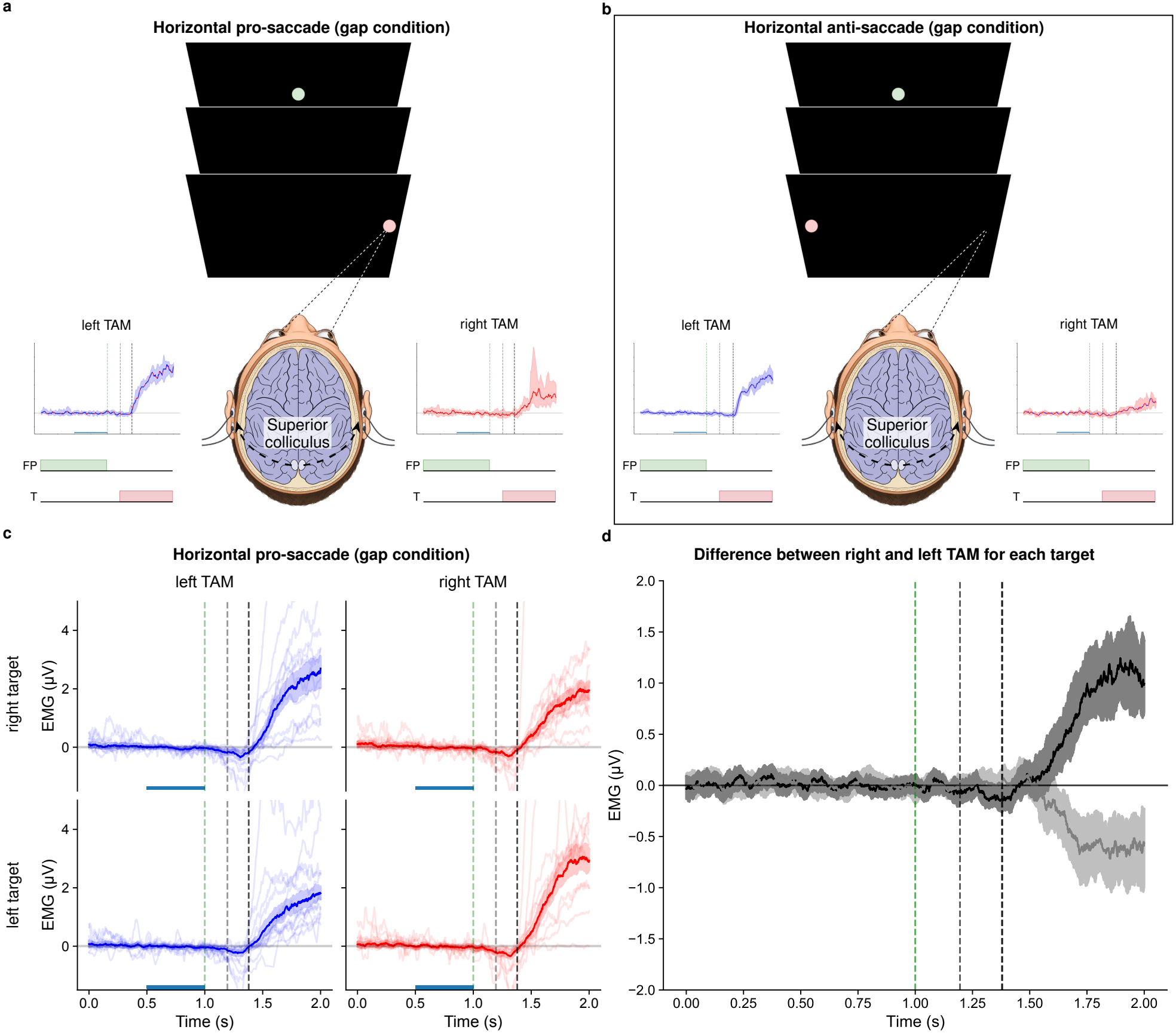
Horizontal saccades evoke bilateral TAM contraction in which the muscle contralateral to the saccade dominates. **a**, Horizontal pro-saccade task, gap condition (n = 12). A central fixation point (FP, green) was extinguished 200ms before a lateral target (T, red) appeared, and participants looked at the target. Surface EMG of the left and right transverse auricular muscles (TAM) was recorded in synchrony with eye tracking. Insets: example contraction of the left (blue) and right (red) TAM for a right target, with the FP and T timelines below. **b**, Same as a for the anti-saccade task (n = 1), in which the participant looked to the side opposite the target. The TAM contralateral to the saccade still dominated, suggesting that the asymmetry follows the direction of the movement, not the side of the target. **c**, Horizontal pro-saccades, gap condition: TAM contraction aligned on trial onset (0 s) for right (top) and left (bottom) targets, from the left (blue, left column) and right (red, right column) TAM. Thin lines: individual participants (n = 12). Thick line and shading: median and 99% confidence interval. Vertical dashed lines: FP offset (green), target onset (grey) and median saccade onset (black). Blue bar: baseline window. Post-saccadic contraction’s onset relative to saccade onset: right target, right TAM 42.4ms [34.2, 58.6] and left TAM 52.0ms [41.0, 69.4]; left target, right TAM 42.8ms [24.2, 67.2] and left TAM 27.0ms [1.0, 47.2]. Post-saccadic contraction’s amplitude: right target, right TAM 2.04 μV [1.86, 2.25] and left TAM 2.74 μV [2.37, 3.04]; left target, right TAM 3.14 μV [2.90, 3.46] and left TAM 1.86 μV [1.74, 2.05]. Right and left TAM did not differ in onset (right − left TAM: right target, −8.8ms [−28.8, 12.4], P = 0.34; left target, 15.6ms [−15.4, 54.7], P = 0.36). The TAM contralateral to the saccade reached a larger amplitude (right − left TAM: right target, −0.68 μV [−1.05, −0.27], P = 6.9 × 10^−4^; left target, 1.27 μV [0.97, 1.62], P < 0.001). **d**, Right − left TAM difference, computed trial by trial, for left (dark grey) and right (light grey) targets. Line and shading: median and 99% confidence interval. Vertical dashed lines: FP offset (green), target onset (grey) and median saccade onset (black). After saccade onset the difference first stays close to zero (symmetrical phase). It then becomes positive for left targets and negative for right targets: the TAM contralateral to the saccade dominates. The symmetrical phase lasted 155.2ms [110.8, 236.2] for right targets and 132.4ms [38.2, 205.8] for left targets. The maximal absolute difference was 0.84 μV [0.62, 1.04] for right targets and 1.33 μV [1.07, 1.59] for left targets. Right and left targets did not differ in the duration of the symmetrical phase (right − left target, 27.4ms [−60.5, 143.3], P = 0.67). The maximal difference was larger for left targets (right − left target, −0.5 μV [−0.8, −0.2], P = 2.2 × 10^−3^). Values in brackets: median [95% bootstrap confidence interval]. P values: bootstrap tests.

**Fig. 2.**
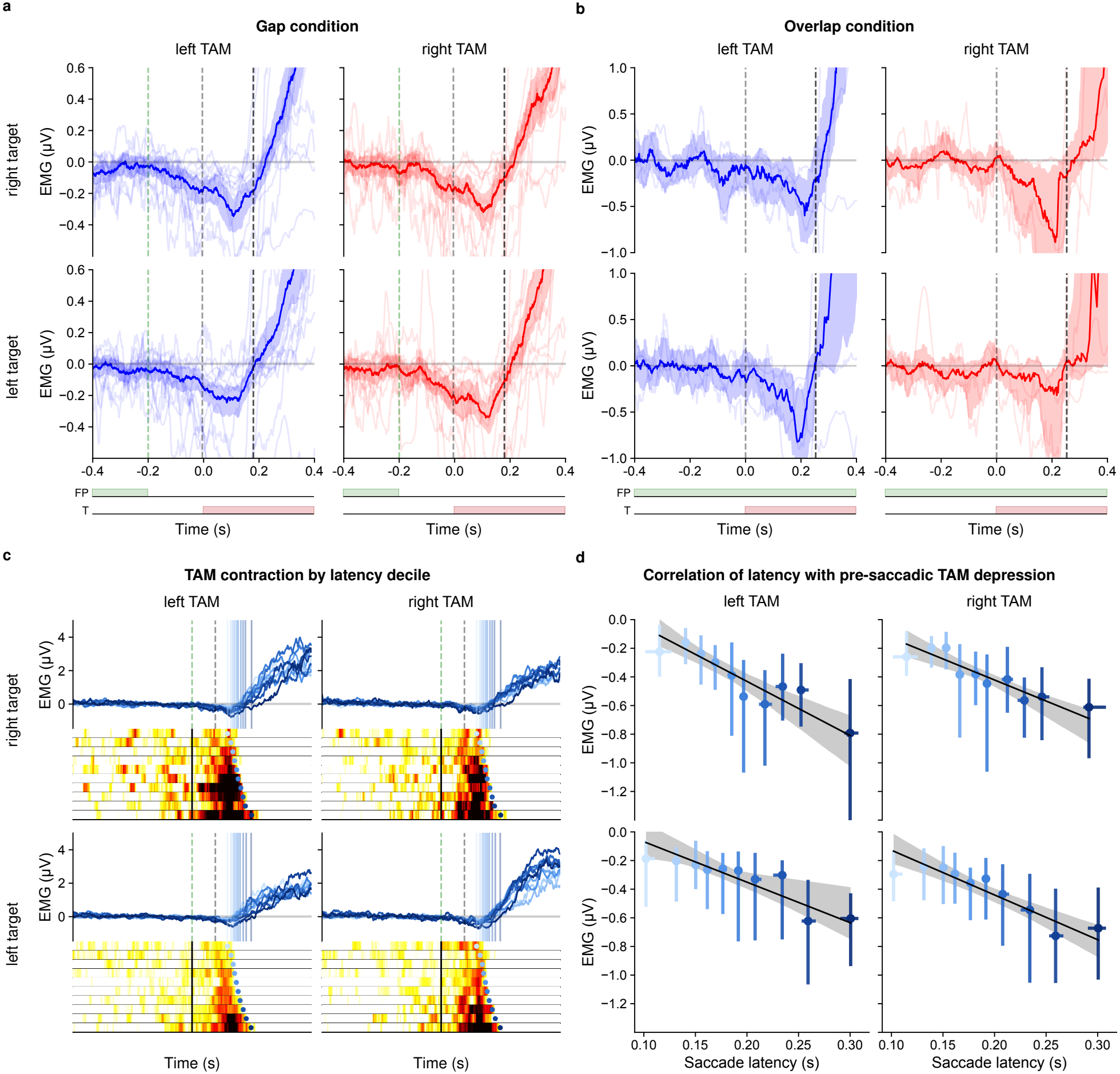
The pre-saccadic depression of TAM contraction follows the state of fixation and scales with saccade latency. **a**, Horizontal pro-saccades, gap condition: TAM contraction aligned on fixation offset for right (top) and left (bottom) targets, from the left (blue, left column) and right (red, right column) TAM. Thin lines: individual participants (n = 12). Thick line and shading: median and 99% confidence interval. Vertical dashed lines: FP offset (green), target onset (grey) and median saccade onset (black). Below each column: FP and T timelines. Presaccadic depression’s onset relative to target onset: right target, right TAM −73.2ms [−97.7, −56.7] and left TAM −72.6ms [−132.6, −44.0]; left target, right TAM −92.6ms [−111.6, −45.5] and left TAM −29.4ms [−124.8, −2.2]. Presaccadic depression’s amplitude: right target, right TAM −0.33 μV [−0.40, −0.26] and left TAM −0.35 μV [−0.43, −0.28]; left target, right TAM −0.35 μV [−0.42, −0.30] and left TAM −0.26 μV [−0.33, −0.20]. The depression peaked 65–90ms before saccade onset. Right and left TAM did not differ in onset (P ≥ 0.37) or peak time (P ≥ 0.54). Their amplitudes did not differ for right targets (P = 0.61) and differed slightly for left targets (right − left TAM, −0.09 μV [−0.18, −0.003], P = 0.043). **b**, Same as a for the overlap condition (n = 4), in which the FP stays on throughout the trial. The depression began only after target onset. Presaccadic depression’s onset relative to target onset: right target, right TAM 65.6ms [28.1, 144.4] and left TAM 144.2ms [66.4, 152.2]; left target, right TAM 136.8ms [42.6, 152.8] and left TAM 101.4ms [40.9, 151.1]. Presaccadic depression’s amplitude: right target, right TAM −0.96 μV [−1.62, −0.25] and left TAM −0.60 μV [−0.84, −0.40]; left target, right TAM −0.40 μV [−0.97, −0.20] and left TAM −0.88 μV [−1.09, −0.50]. The depression peaked 39–60ms before saccade onset. Right and left TAM did not differ in onset (P ≥ 0.21), amplitude (P ≥ 0.20) or peak time (P ≥ 0.38). **c**, Horizontal pro-saccades, gap condition, trials sorted by saccade-latency decile. Top of each panel: median TAM contraction for each decile, from light blue (shortest latencies) to dark blue (longest). Thin vertical lines: saccade onset of each decile. Bottom of each panel: activity maps ordered by decile. Dots: saccade onset. Vertical dashed lines: FP offset (green) and target onset (grey). **d**, Horizontal pro-saccades, gap condition: pre-saccadic TAM depression as a function of saccade latency. Dots and bars: median and 95% confidence interval for each decile, colored as in c. Black line and shading: linear fit and its 95% confidence band. Longer latencies came with a deeper depression for both TAMs and both target sides. Slopes, in μV s^−1^: right target, right TAM −2.54 [−3.77, −1.80], P = 1.9 × 10^−4^, and left TAM −3.67 [−6.01, −2.63], P = 6.7 × 10^−4^; left target, right TAM −3.24 [−4.53, −2.23], P = 3.1 × 10^−4^, and left TAM −2.78 [−3.89, −1.12], P = 3.7 × 10^−4^. Right and left TAM did not differ in slope (right − left TAM: right target, 1.1 [−0.4, 3.6], P = 0.13; left target, −0.4 [−2.4, 1.3], P = 0.63). Values in brackets: median [95% bootstrap confidence interval]. P values: bootstrap tests, except for individual slopes in d (Wald test).

Before the saccade, TAM contraction correlated with the fixation state and remained stable. Right before saccade onset, contraction of both TAMs fell below the fixation baseline. In the gap condition, it began after the fixation offset, 29–93 ms before the target appeared and reached its minimum (−0.26 to −0.35 μV) 65–90 ms before saccade onset (Fig. 2a). Both TAMs behaved alike: they did not differ in onset (P ≥ 0.37) or peak time (P ≥ 0.54), and their amplitudes differed only slightly for left targets (right − left TAM, −0.09 μV [−0.18, −0.003], P = 0.043). In the overlap condition (n = 4), with the fixation point still on, it began only after target onset (66–144 ms), again with no difference between TAMs (P ≥ 0.20; Fig. 2b). Therefore, the timing of this pre-saccadic depression is linked to the fixation state rather than to the sensory input provided by the target. As expected from the classical gap effect, median saccadic latency was shorter in gap than in overlap trials^13,18^ (172ms vs 253ms, +79ms, p=0.017). Within the gap condition, the depression also scaled with latency: the longer the saccade latency, the deeper the depression, with similar slopes for both TAMs and both target sides (−2.5 to −3.7 μV s^−1^, all P < 0.001; right − left TAM, P ≥ 0.13; Fig. 2c,d). A similar depression was observed for vertical saccades and for horizontal saccades of 10° and 20° (Supplementary Fig. 1). The OPN themselves are unlikely to be the relay that could explain this depression as their projections are inhibitory^14^. This would mean that a direct OPN input to PLZ would suppress TAM motoneurons activity during fixation, and their pre-saccadic pause would increase, not decrease, TAM contraction. We therefore propose that the depression reflects the withdrawal of an excitatory tonic activity from the rostral SC, reaching directly the facial nuclei (Fig. 3a), with the OPNs pause as its parallel marker in the saccade generator. In the cat, rostral collicular sites evoke both excitatory and inhibitory potentials in facial motoneurons^12^, so the sign of this input to pinna motoneurons remains to be established.

**Fig. 3.**
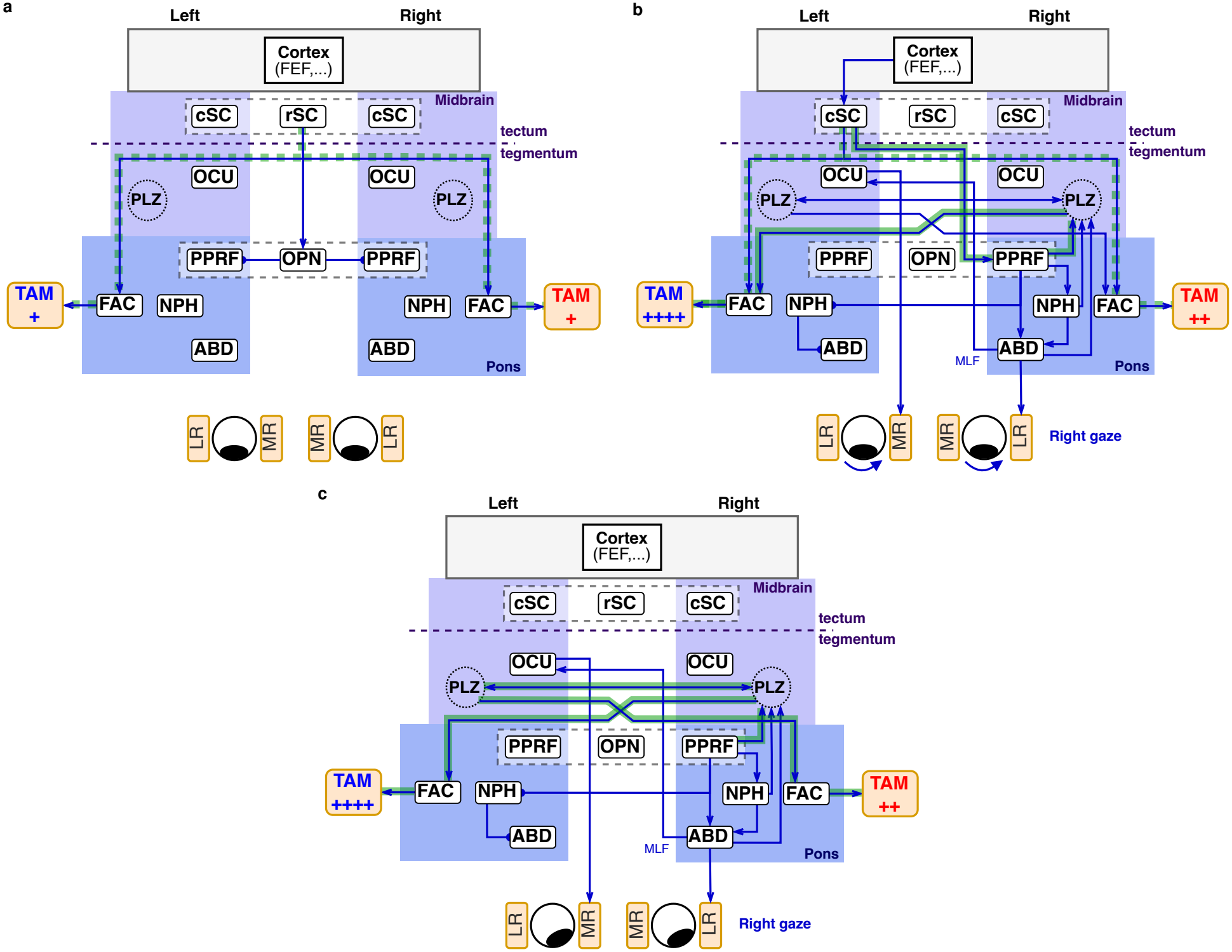
Brainstem connections that could account for oculo-auricular coactivation before, during and after a saccade. **a**, During central fixation. The rostral superior colliculus (rSC) excites the omnipause neurons (OPN), which hold the paramedian pontine reticular formation (PPRF) in check. The rSC also drives both facial nuclei (FAC) through direct bilateral pathways. Both TAMs receive a low, symmetrical tonic activation (+). **b**, Triggering a saccade to the right. The frontal eye field (FEF) activates the left caudal superior colliculus (cSC). The left cSC drives both FAC through direct bilateral pathways, and the right PPRF through an indirect crossed pathway. Through the right paralemniscal zone (PLZ), the right PPRF drives the left FAC. The left TAM, contralateral to the saccade, therefore dominates (++++ versus ++). The right PPRF also drives the right abducens nucleus (ABD), which moves the eyes to the right: directly through the right lateral rectus (LR), and through the medial longitudinal fasciculus (MLF) and the left oculomotor nucleus (OCU) for the left medial rectus (MR). **c**, After the saccade to the right. The nucleus prepositus hypoglossi (NPH) and the PLZ maintain the asymmetric activation while gaze is held to the right. Solid green lines: indirect contralateral, polysynaptic pathways. Dotted green lines: direct bilateral, monosynaptic pathways. Blue lines: other connections for oculomotor system. Left TAM in blue, right TAM in red; + to ++++, level of TAM activation.

After saccade onset, contraction rose in both TAMs, 27–52 ms after the eyes started to move with no difference between TAMs (P ≥ 0.34). This happens in two phases: an initial symmetrical rise, of similar amplitude on both sides, followed by an asymmetrical phase in which the TAM contralateral to the saccade direction increased more than the ipsilateral one (Fig. 1c,d). The symmetrical phase lasted 155 ms [111, 236] for right targets and 132 ms [38, 206] for left targets (P = 0.67), after which the right − left difference reached 0.84 μV [0.62, 1.04] and 1.33 μV [1.07, 1.59], respectively (Fig.1d). This has been reported during eccentric gaze in earlier EMG work^7^; in head-fixed cats, pinna movements likewise accompany saccades to visual targets^2^. More recently, equal contraction of both TAMs has been reported^4^, but their analyses relied on TAMs’ response onsets, 90–159ms after saccade onset, which largely overlap with the symmetrical phase, before the contralateral dominance develops. In one participant, during anti-saccades, when the target appeared on the opposite side of the saccade direction, the contralateral TAM to the saccade direction remained the most contracted (Fig. 1b). This suggests that the asymmetry follows the direction of the movement, not the side of the target. The contraction rise stayed locked to saccade onset across latency deciles (Fig. 2c) and was absent for maximal vertical saccades (Supplementary Fig. 1a). It was also weak for horizontal saccades of 10° and 20° (Supplementary Fig. 1b,c), suggesting that it depends on both saccade direction and amplitude. These observations correlate with the signatures of the caudal SC–PPRF horizontal saccade command^15^. These two phases of TAM contraction can be explained by the two pathways reported in Cat physiology (Fig. 3b). First, each colliculus contacts the pinna motoneurons of both sides through direct monosynaptic and disynaptic pathways^12^. This bilateral input could produce the initial symmetrical phase. Second, the PLZ shapes the asymmetry. For the rightward saccade, the left caudal SC drives the contralateral (right) PPRF^15^, which projects to the (right) PLZ^19^. It also sends monosynaptic excitation to pinna motoneurons across the midline^20^, that would then raise contraction of the left TAM, contralateral to the saccade. The tecto-reticulo-facial route has indeed been proposed to coordinate eye, head and pinna movements^20^. Lesions in patients that abolish TAM co-contraction on one side are consistent with such crossed pathways^7^. After the saccade, TAM contraction did not return to baseline: it kept rising, then stayed elevated throughout eccentric fixation with the same contralateral dominance (right target: left TAM 2.74 μV [2.37, 3.04] versus right TAM 2.04 μV [1.86, 2.25], P = 6.9 × 10^−4^; left target: right TAM 3.14 μV [2.90, 3.46] versus left TAM 1.86 μV [1.74, 2.05], P < 0.001; Fig. 1c). This is in line with the tonic gaze-related activity reported earlier^6^. The collicular saccade burst, by contrast, ends with the movement^15^. A phasic SC command cannot by itself sustain TAM contraction; a downstream stage must turn the burst into a tonic signal. For the eyes, this is the horizontal neural integrator of NPH and medial vestibular nucleus^16,17,21^. In the cat, the NPH and adjacent pontine reticular formation are the most distinct gaze-related inputs to the PLZ, alongside the medial vestibular and abducens nuclei^19^. An integrator signal reaching the PLZ could therefore hold the asymmetric TAM contraction at the new eye position (Fig. 3c). However, the differences in dynamics between the NPH activity (fast and related to the saccade) and the TAMs contraction (slower and related to the PLZ activity) remain to be determined.

A vestigial orienting muscle thus reflects three phases of gaze control in the intact human brain: tonic fixation, a direction-specific saccade command and post-saccadic integration. Bilateral TAM recording offers a non-invasive readout of collicular and brainstem gaze signals at the level of the facial motor system, with potential use in facial-nerve assessment^22^ and in disorders of the brainstem oculomotor circuit, where the OAP can be altered^7,23,24^. It also provides a physiological basis for auricular stimulation approaches currently tested in neurological disease^25^.

## Methods

### Participants

Sixteen healthy adults took part in the study (10 women and 6 men; mean age ± s.d. = 28.2 ± 6.2 years, range 19–40 years; 15 right-handed, 1 left-handed). Three of them could not be analysed because their EMG signal was too noisy; the analyses therefore include 13 participants. None reported neurological, otological or ophthalmological disorders, and all had normal or corrected-to-normal vision. Not every participant performed every task; the tasks and number of blocks recorded are listed below. The study was promoted by the Inserm (protocol C13-41, approved by the Ile-de-France I ethics committee) and conducted in accordance with the Declaration of Helsinki. All participants gave written informed consent.

### Eye-movement recording and tasks

Participants sat with the head stabilized by a chin rest in front of a 7-inch screen (1024×600pixels, refresh rate 66.543Hz) placed at 20 cm with a cone fixed to the device (+/-20° field of view in the transverse plane and +/-11.8° field of view in the sagittal plane). Eye movements were recorded binocularly (one camera by eye) with the neuroClues eye tracker (neuroClues, Belgium) at a sampling rate up to 399.26Hz (with a ratio of 1 to 6, based on the screen’s refresh rate and the synchronization of the two clocks), without participant calibration. The same system generated the visual stimuli and the task events, and detected saccades online; saccade latency was taken from the left-eye recording. Targets were 0.5° squares on a black background.

Each trial began with a central fixation point (FP, green square). After a fixation period of random duration (2.5 to 4.5 s with a 0.5s step), the FP was extinguished and, after a 200-ms gap (gap condition), a lateral target (T, red square) appeared for 1.5 s, randomly to the right or to the left. When the target disappeared, the central FP reappeared and participants returned their gaze to it. Each block contained 20 trials, with the target appearing 10 times on each side in random order. The following tasks were used:

- Horizontal pro-saccades of maximal amplitude (gap condition; Figs. 1 and 2a,c,d). The target appeared at 10° of eccentricity and participants were instructed to make a horizontal saccade of maximal amplitude towards the side of the target, and to hold this eccentric gaze until the target disappeared. 12 subjects completed 49 blocks in total.
- Horizontal saccades of fixed amplitude (gap condition). Targets appeared at 10° or 20° of eccentricity and participants looked at the target. 7 subjects completed 40 blocks in total.
- Vertical pro-saccades of maximal amplitude (gap condition). The target appeared 10° above or below the FP and participants made a vertical saccade of maximal amplitude towards it. 7 subjects completed 14 blocks in total.
- Horizontal anti-saccades of maximal amplitude (gap condition; Fig. 1b). Participants were instructed to look as far as possible to the side opposite the target. 1 subject completed 2 blocks in total.
- Horizontal pro-saccades of maximal amplitude, overlap condition (Fig. 2b). Same as above, except that the FP remained visible after target onset, for the whole trial; the target appeared at 16° of eccentricity. 4 subjects completed 11 blocks in total.

### EMG recording and synchronization

Surface EMG was recorded from the left and right transverse auricular muscles (TAM) and from the left and right splenius capitis, not analysed here. Electrodes were placed on the posterior surface of the auricle, with the active electrode on TAM muscle belly (located on the outer edge of the pinna, at the level of the external auditory canal) and the reference electrode located on the upper part of the pinna, facing the antihelix, inter-electrode distance less than 1 cm; ground electrode on the spinous process of the seventh cervical vertebra. Signals were amplified with a D360 isolated patient amplifier (Digitimer Ltd., UK; D360 client software) and digitized at 5,000 Hz with a Power 1401 mk2 interface and Signal software (v5.02; Cambridge Electronic Design, UK). During each trial, the eye tracker set a TTL signal recorded on a channel of the acquisition interface. Offline, trials were identified in the EMG recording as TTL epochs above 2V, numbered in order and matched to the eye-tracker trials. Task events (FP offset, target onset and offset, saccade onset) were placed on the EMG time base from the trial parameters and the saccade latency measured by the eye tracker.

### Signal processing

Saccade onset and latency were detected automatically by the neuroClues software. Only trials in which a saccade was detected were kept.

EMG analyses were performed on each continuous recording before segmentation. The signal was centred on its mean, converted to μV, band-pass filtered between 20 and 450 Hz, full-wave rectified and low-pass filtered at 10 Hz to obtain its envelope. Both filters were fourth-order Butterworth filters applied forwards and backwards (zero phase).

Noisy trials were rejected when the s.d. of the envelope exceeded 2 μV during the fixation. For each remaining trial, the mean envelope during the 500 ms before FP offset (gap condition) or before target onset (overlap condition) was subtracted, so that activity is expressed in μV relative to fixation. Trials of all participants were then pooled for each TAM and target side. Event times shown in the figures (FP offset, target onset, saccade onset) are the medians across trials. Curves for individual participants show the median across that participant’s trials.

### Group curves and bootstrap

Group curves are the median across trials of the baseline-corrected envelope, sample by sample. Their confidence interval was obtained by bootstrap: trials were resampled with replacement and the median was recomputed at each sample, with a number of resamples equal to 20 times the number of trials. Shading on the curves shows the 99% percentile interval of these resampled medians. All the measures below were computed on each resampled median curve, giving a bootstrap distribution for each measure; values are reported as the median and 95% percentile interval of this distribution.

### Quantification

#### Post-saccadic activity (Fig. 1c)

The baseline of each resampled curve was its mean and s.d. during the 500 ms before FP offset. Onset was the first time after the median saccade onset at which the curve exceeded the baseline mean + 2 s.d. for at least 50 ms, expressed relative to the median saccade onset. Amplitude was the maximum of the curve from the median saccade onset to the end of the epoch.

#### Symmetrical phase (Fig. 1d)

The right − left TAM difference was computed trial by trial and bootstrapped as above. For right targets, the TAM contralateral to the saccade is the left TAM and the difference becomes negative; for left targets it becomes positive. The end of the symmetrical phase was the last time after the median saccade onset at which the resampled difference still had the opposite sign (positive for right targets, negative for left targets); its duration was measured from the median saccade onset. The maximal difference was the maximum of the absolute difference after the median saccade onset.

#### Pre-saccadic depression (Fig. 2a,b)

The analysis window ran from the median FP offset (gap condition) or the median target onset (overlap condition) to the median saccade onset. The baseline was the mean and s.d. of the curve during the 500 ms before FP offset (gap condition) or before target onset (overlap condition). Onset was the first time at which the curve fell below the baseline mean − 2 s.d, relative to the median target onset. Amplitude was the minimum of the curve between the median target onset and the median saccade onset, and peak time the time of this minimum relative to the median saccade onset.

#### Latency deciles (Fig. 2c,d)

For each TAM and target side, the pooled trials of the gap condition were sorted into ten deciles of saccade latency. For each decile, the median curve and the median latency were bootstrapped as above (95% percentile intervals). The depression of each decile was the most negative value of its median curve after FP offset. Depression was related to the median latency of the deciles by orthogonal (total least-squares) regression on the ten deciles. The 95% confidence band and the confidence interval of the slope were obtained by resampling the deciles with replacement (2,000 resamples). The P value of each slope is from an ordinary least-squares regression on the same ten points (Wald test).

### Statistics

Comparisons between right and left TAM, or between target sides, used the bootstrap distributions of the measures defined above. The two distributions were brought to the same size by random subsampling without replacement, subtracted element by element, and the difference was summarized by its median and 95% percentile interval. The two-sided P value was twice the smaller of the proportions of differences ≤ 0 and ≥ 0. As bootstrap distributions contain about 20 resamples per trial, the smallest P value that can be estimated is of the order of 10^−4^. Slopes were compared in the same way using their bootstrap distributions.

## Data availability

The data supporting the findings of this study are available from the corresponding author upon reasonable request. Analyses were performed in Python 3.13 with NumPy 2.3.0, SciPy 1.15.3, pandas 2.3.0, Numba 0.67.0, scikit-learn 1.7.2, Matplotlib 3.10.3 and seaborn 0.13.2.

## Competing interests

P.M.D. and P.P. are co-founders of neuroClues (P3Lab), which manufactures the eye tracker used in this study. T.P. is employed by neuroClues.fr as part of a CIFRE doctoral fellowship.

**Supplementary Fig. 1.**
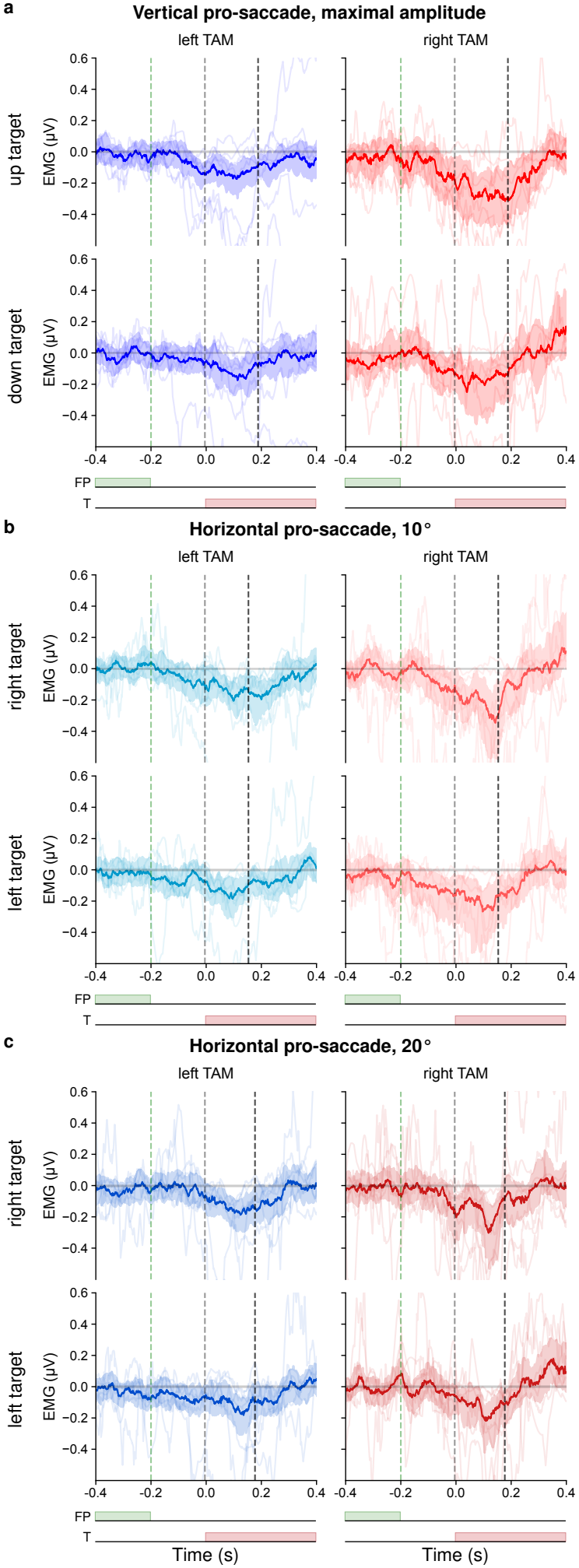
The pre-saccadic depression of TAM contraction is also observed for vertical saccades and for horizontal saccades of 10° and 20°. **a**, Vertical pro-saccades of maximal amplitude, gap condition (n = 7): TAM contraction aligned on fixation offset for up (top) and down (bottom) targets, from the left (blue, left column) and right (red, right column) TAM. Thin lines: individual participants. Thick line and shading: median and 99% confidence interval. Vertical dashed lines: FP offset (green), target onset (grey) and median saccade onset (black). Below each column: FP and T timelines. Contraction of both TAMs fell below the fixation baseline before saccade onset, then returned towards baseline. **b**, Same as a for horizontal pro-saccades to right (top) and left (bottom) targets at 10° of eccentricity (n = 7). **c**, Same as b for targets at 20° of eccentricity (n = 7).

## References

1. Shakespeare, W. A Midsummer Night’s Dream. (1600).

2. Populin, L. C. & Yin, T. C. T. Pinna Movements of the Cat during Sound Localization. J. Neurosci. 18, 4233–4243 (1998).

3. SAK WILSON, M. A NOTE ON AN ASSOCIATED MOVEMENT OF THE EYES AND EARS IN MAN. Rev. Neurol. Psychiatry (1908).

4. Tsai, T. I. et al. Physiological oculo-auricular-facial-mandibular synkinesis elicited in humans by gaze deviations. Journal of Neurophysiology 127, 984–994 (2022).

5. Heuser, M. Function and innervation of the involuntary M. retroauricularis. J Neurol 213, 327–333 (1976).

6. Schmidt, D. & Thoden, U. Co-activation of the M. transversus auris with eye movements (Wilson’s oculo-auricular phenomenon) and with activity in other cranial nerves. Albrecht v Graefes Arch. klin. exp. Ophthal. 206, 227–236 (1978).

7. Urban, P. P., Marczynski, U. & Hopf, H. C. The oculo-auricular phenomenon: Findings in normals and patients with brainstem lesions. Brain 116, 727–738 (1993).

8. Hackley, S. A. Evidence for a vestigial pinna-orienting system in humans. Psychophysiology 52, 1263–1270 (2015).

9. Strauss, D. J. et al. Vestigial auriculomotor activity indicates the direction of auditory attention in humans. eLife 9, e54536 (2020).

10. Henkel, C. K. & Edwards, S. B. The superior colliculus control of pinna movements in the cat: Possible anatomical connections. J of Comparative Neurology 182, 763–776 (1978).

11. Stein, B. E. & Clamann, H. P. Control of Pinna Movements and Sensorimotor Register in Cat Superior Colliculus. Brain Behav Evol 19, 180–192 (1981).

12. Vidal, P. P., May, P. J. & Baker, R. Synaptic organization of the tectal-facial pathways in the cat. I. Synaptic potentials following collicular stimulation. Journal of Neurophysiology 60, 769–797 (1988).

13. Buttner-Ennever, J. A., Horn, A. K. E., Henn, V. & Cohen, B. Projections from the superior colliculus motor map to omnipause neurons in monkey. J. Comp. Neurol. 413, 55–67 (1999).

14. Horn, A., Buttner-Ennever, J., Wahle, P. & Reichenberger, I. Neurotransmitter profile of saccadic omnipause neurons in nucleus raphe interpositus. J Neurosci 14, 2032–2046 (1994).

15. Sparks, D. L. Translation of sensory signals into commands for control of saccadic eye movements: role of primate superior colliculus. Physiological Reviews 66, 118–171 (1986).

16. Moschovakis, A. K. The neural integrators of the mammalian saccadic system. Front Biosci 2, d552–577 (1997).

17. Leigh, R. J. & Zee, D. S. Gaze Holding and the Neural Integrator. in The Neurology of Eye Movements 0 (Oxford University Press, 2015). doi:10.1093/med/9780199969289.003.0006.

18. Reuterlorenz, P., Oonk, H., Barnes, L. & Hughes, H. EFFECTS OF WARNING SIGNALS AND FIXATION POINT OFFSETS ON THE LATENCIES OF PROSACCADES VERSUS ANTISAC-CADES - IMPLICATIONS FOR AN INTERPRETATION OF THE GAP EFFECT. EXPERIMENTAL BRAIN RESEARCH 103, 287–293 (1995).

19. Henkel, C. K. Afferent sources of a lateral midbrain tegmental zone associated with the pinnae in the cat as mapped by retrograde transport of horseradish peroxidase. J of Comparative Neurology 203, 213–226 (1981).

20. May, P. J., Vidal, P. P. & Baker, R. Synaptic organization of tectal-facial pathways in cat. II. Synaptic potentials following midbrain tegmentum stimulation. Journal of Neurophysiology 64, 381–402 (1990).

21. Anastasio, T. J. & Robinson, D. A. Failure of the oculomotor neural integrator from a discrete midline lesion between the abducens nuclei in the monkey. Neuroscience Letters 127, 82–86 (1991).

22. Rüschenschmidt, H., Volk, G. F., Anders, C. & Guntinas-Lichius, O. Electromyography of Extrinsic and Intrinsic Ear Muscles in Healthy Probands and Patients with Unilateral Postparalytic Facial Synkinesis. Diagnostics 12, 121 (2022).

23. Jiménez-Escrig, A., San-Millan, J. M. & Barón, M. Oculo-auricular phenomenon secondary to vestibular dysfunction. Movement Disorders 17, 1394–1395 (2002).

24. Hobson, D. E. & Borys, A. E. Oculo-Auricular Synkinesia Post Bell’s Palsy Causing Unilateral Wilson’s Phenomenon. Movement Disord Clin Pract 7, 564–566 (2020).

25. Fernandez, H. H. et al. Intrinsic auricular muscle zone stimulation for Parkinson disease: The EARSTIM-PD Phase II multi-center pilot study results. Parkinsonism & Related Disorders 121, 105959 (2024).

